# The competing role of stability and efficiency during gait and locomotor adaptations: a simulation study

**DOI:** 10.64898/2026.12.04.771305

**Authors:** Giacomo Severini, Andrea Ortiz-Cuadros, Paolo Bonato, David Muñoz

## Abstract

Predictive simulations treat walking as the solution to an optimal control problem, in which several competing objectives are balanced against each other. Many different methods have been used to build these simulations, but most rely on a similar set of objectives: minimizing energy cost, maximizing stability, and keeping the movement smooth. Experimental studies of locomotor adaptation show that energy cost and stability both have a strong short-term effect on how people adjust their gait. This suggests that the two are dominant terms in the implicit cost function that guides motor behavior. However, these two objectives intuitively compete, as enhancing balance may increase energetic demand, making more stable gaits less energetically efficient. Moreover, humans may need to prioritize one objective over the other depending on the context. To investigate this trade-off, this work examines the interaction between stability and efficiency within predictive simulations of unperturbed and perturbed gait. We used a physiologically inspired hybrid CPG/reflexes control architecture to develop predictive simulations of gait constructed to selectively emphasize either stability or energetic cost. We analyzed the Pareto front arising from different combinations of stability and efficiency weights, confirming a competing role between these two objectives. We then replicated, in the simulations, a previously published robot-based locomotor adaptation paradigm, where step length was either unilaterally increased or decreased, triggering an adaptive response. We found that optimizing primarily for energy efficiency allowed for adapting to perturbations that increased step length. Conversely, we found that optimizing primarily for stability allowed for adapting to perturbations that decreased step length. These results support a context-dependent prioritization of stability and efficiency, providing a mechanistic interpretation of locomotor adaptation within a predictive simulation framework.

## Introduction

Human gait is frequently modeled as an optimal movement arising from the minimization of a task-specific cost function under biomechanical constraints. Predictive simulations based on optimal control problems have been shown to be able to reproduce key steady-state features of walking [1], [2], [3]. Predictive simulations of gait can be developed using controller-based approaches, where predefined neuromuscular control laws generate movement dynamics [1], [4], [5], artificial intelligence–based controllers, where control policies are learned from data or through reinforcement learning to produce stable locomotion [6], [7], [8], or trajectory optimization methods, where states and excitations are computed by solving an optimal control problem that minimizes a task-specific cost function subject to musculoskeletal dynamics [2], [9]. Despite the different possible formulations of predictive simulations of gait, most implementations share similar elements in their cost function, that is, in the objective of the simulation.

Across formulations, objective functions commonly include minimization of muscle effort or activation (often expressed as sums of squared or cubed activations [10]), metabolic energy expenditure, indirect measures of stability (e.g. penalization of falls, penalties on trunk accelerations and angular momentum), tracking or regulation of walking speed, and regularization terms that promote the periodicity of the gait cycle [4], [9], [11]. Additional terms may penalize joint accelerations and torques, reserve actuator use, or deviations from symmetry, but these are typically simulation-specific elements or constraints built around the same core elements of effort, energetic cost, stability, task performance and dynamical regularization.

Studies on locomotor adaptation indicate that energy efficiency and gait stability are central drivers of step-to-step adjustments during walking, supporting the view that these variables are components of the internal cost function minimized by the nervous system [12], [13], [14], [15], [16], [17]. In humans, preferred walking speed and step frequency closely track minima in metabolic energy expenditure [18], [19], and subjects adapt their gait to reduce energetic cost when external conditions are altered, including in split-belt paradigms [12], [17]. In parallel, stability constraints modulate foot placement and trunk control, particularly under perturbations, consistent with active regulation of dynamic balance [20], [21], [22]. Comparable principles are observed in animal locomotion, where gait transitions and stride parameters align with energetic optima and stability constraints across speeds [23]. Together, these findings support the interpretation that energy efficiency and stability represent core components of the cost function governing neural control of gait.

Energy efficiency and stability represent partially competing objectives in gait. Strategies that improve balance, such as increasing step width or co-contraction, elevate metabolic cost [24], whereas narrower, energetically economical steps reduce stability margins [20], [22]. In our previous work [14], [15], [16], we argued for the primacy of stability over efficiency during locomotor adaptations, proposing that perturbations are initially countered to maximize stability, whereas energy optimization, although a clear component of long-term gait adaptation, is not necessarily optimized over shorter time frames. A recent simulation study using a minimal model of bipedal walking confirmed this [13], demonstrating that much of human gait adaptation, across split-belt treadmill walking, asymmetric leg loads and exoskeleton conditions, can be accounted for by a hierarchical model in which a stabilizing feedback controller provides immediate dynamic balance and a reinforcement learning mechanism gradually improves performance (including energy minimization) while maintaining stability.

To shed additional light on the potentially competing relationship between stability and efficiency in gait, here we investigated their roles during unperturbed and perturbed gait using predictive simulations based on a pre-optimized physiologically inspired hybrid controller [5]. We first investigated whether re-optimizing the controller for stability and efficiency, in different combinations of importance, during standard gait highlighted the competing nature of these two goals. We then replicated in simulation a robot-based locomotor adaptation paradigm [14], [15] that we previously developed, and tested whether optimizing for different combinations of stability and energy efficiency explains the adaptation patterns observed in those experiments. Our results highlighted a clear competing relationship between stability and efficiency, represented by a convex Pareto front of optimal solutions in the efficiency/stability fitness space, where systematically improving one of the two parameters led to a decrease in fitness in the other. We also show, in our replication of the robot-based locomotor adaptation paradigm, that perturbations unilaterally increasing step length are rejected when the main goal is optimizing efficiency, while perturbations unilaterally decreasing step length are rejected when the main goal is optimizing stability.

## Methods

### Biomechanical model and neural controller

The simulations were based on a simple 2D biomechanical model derived from the one developed by Delp and colleagues [25], which was also used in our previous work [5]. The human body is represented by seven segments, namely feet, shanks, thighs and HAT (head-arms-torso). The model has 9 degrees of freedom (DoFs), consisting of pelvis tilt and anteroposterior-longitudinal translations, and hip, knee and ankle sagittal-plane rotations. The model also has two 3-cm contact spheres for each foot (positioned at the talus and toes; Fig. 1a). The model includes 18 Hill-type muscles (9 per leg): hamstrings (Ham), biceps femoris short head (BF), gluteus maximus (GMax), iliopsoas (ILP), vastus medialis (VAS), rectus femoris (RF), gastrocnemius medialis (GAS), soleus (SOL) and tibialis anterior (TA). The model was implemented in the SCONE software [26] using the Hyfydy simulation engine [27]. Hyfydy utilizes a semi-implicit Euler integrator. The integration time step *dt* was here set to 0.001 seconds. The neural controller employed in this study is based on the one proposed in [5]. The controller is a hybrid controller composed of CPGs, reflexes and a proportional-derivative (PD) controller that regulates the inclination of the torso (called balance controller), similar to the one presented in [4] (Fig. 1a).

**Fig. 1.**
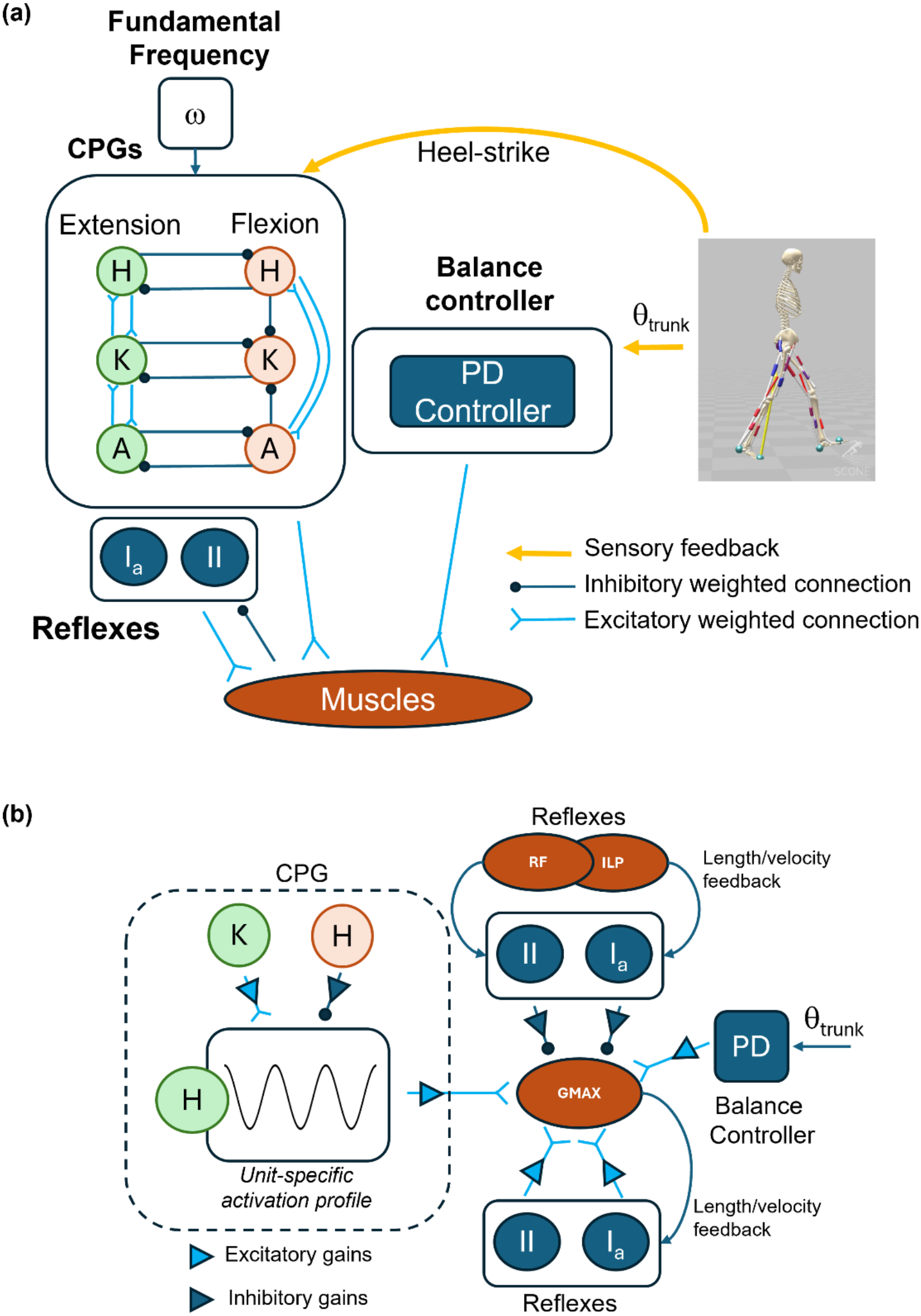
The controller architecture. (a) The controller comprises a CPG architecture composed of six units, each with a specific temporal activation but common fundamental frequency ω, that excite and inhibit each other following the scheme proposed in [28]; I_a_ and II reflex pathways; and a PD controller that controls the inclination of the trunk. All these components provide inhibition or excitation to the muscular models. (b) Example of control of the GMAX muscle, a hip extensor. The muscle receives as input the hip extension-specific activation profile, excited and inhibited by the knee extensor unit and the hip flexion unit respectively, plus self-excitation and antagonist inhibition from I_a_ and II reflexes and excitatory input from the Balance Controller.

### CPGs

The CPG architecture is based on the one implemented in [5] which was inspired by the Unit Burst Generator (UBG) model [28]. The UBG model is composed of joint-specific bursting units distributed in a network which consists of inhibitory and excitatory synapses (Fig. 1a). Each unit has a specific activation pattern. The output of each unit is determined by the coupling between units and by a fundamental frequency *ω* that acts as a clock function. We implemented 12 units, 6 per leg, consisting of flexor and extensor units acting on the hip, knee and ankle and mapping, through weighted connections, to the associated flexor and extensor muscles at each joint. The different units act as reciprocal inhibitors and/or excitators for the other units, following a scheme previously proposed by Grillner and colleagues [28]. In this scheme (Fig. 1a and 1b), pairs of flexor and extensor units acting on the same joint provide reciprocal inhibition. Extensor units provide reciprocal excitation to the units of the closest joint (e.g. hip extensors excite knee extensors, which excite both hip and ankle extensors). Flexor units follow a slightly different inhibition/excitation pattern, with the hip and ankle units inhibiting the knee unit and exciting each other. Each inhibitory and excitatory link is associated with a specific gain that is determined through the optimization procedure (see “Initial Optimization” section). The activation of each unit is based on a raised cosine function:

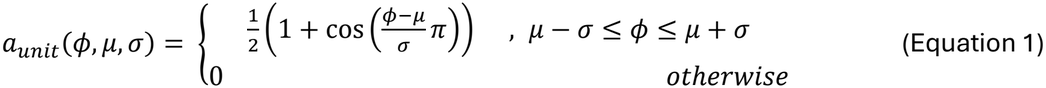

where *ϕ* is the leg-dependent gait phase, *μ* is the position of the peak of the activation in the cycle, and *σ* is the width of the activation pattern. The parameters *μ* and *σ* are derived, for each unit, from the optimization procedure, while *ϕ* increments, for each leg, through the gait phase depending on the value of *ω* and a general coupling factor *γ* (which are both found in the optimization) following the equation (also found in [4]):

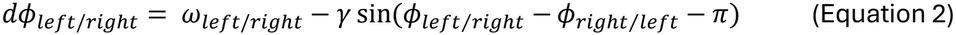

The value of *ϕ* for each leg is reset to zero at each heel-strike event. This latter characteristic of *ϕ* is the main difference between the controller we implemented in [5], which had no phase resetting, and the one proposed here. The phase resetting represents the only feedback signal available to the otherwise fully feedforward CPGs. The unit activation *a_unit_*(*ϕ*, *μ*, *σ*), weighted by an overall gain resulting from all inhibitory and excitatory connections to that unit, is applied to all the muscles connected to the unit through a muscle-specific gain, also determined during the optimization (Fig. 1b). Bi-articular muscles (e.g. the RF) receive input from more than one unit.

### Reflexes and balance controller

The reflexes network and the balance controller represent the fully feedback components of the controller. As in our previous work, here we employed a simple network of reflex pathways. The reflex architecture we employed includes: *Ia* afferents, which provide self-excitation and antagonist inhibition to the muscles based on a velocity-dependent response to stretch; *II* afferents, which provide excitation to the same muscle and inhibition to the antagonist muscle(s) based on muscle length. Each muscle is characterized by two excitatory gains relative to *Ia* and *II*, and one or two inhibitory gains per afferent to its antagonists (Fig. 1b). The gain associated with each reflex pathway is determined through the optimization procedure. The balance controller is an additional feedback controller that is used to regulate the inclination of the HAT complex. This component consists of the trunk control policy originally implemented by Ong and colleagues [11]. The balance controller is implemented based on a state-machine and is only active during early and late stance. The objective of this component is the regulation of the trunk angle by acting on the ILP, GMax and Ham muscles. The controller is a PD controller and its output follows the equation:

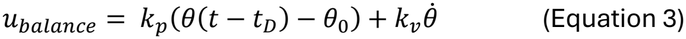

where *k_p_* and *k_v_* are the proportional and derivative gains, *θ* is the trunk angle (to which a time delay equal to 5 ms is applied) and *θ*_0_ is the desired value for the trunk angle.

### Initial Optimization

The model was first optimized considering identical reflex, CPG and balance controller parameters between the left and right legs (to simplify the optimization while reflecting the natural symmetry of unperturbed gait). In this configuration, the model has a total of 100 parameters to be optimized. Specifically, the optimization procedure is used to determine:

○ 7 position offsets to the initial pose (that is a dynamic initial pose captured during heel-strike of the right foot when walking at 1 m/s), to facilitate state space exploration and convergence.
○ 38 CPG parameters, consisting of 24 inter-unit gains and unit-to-muscle gains and 14 parameters controlling the activation profile (frequency, amplitude and phase) of each unit.
○ 46 reflex gains, consisting of 18 excitatory and 28 inhibitory gains.
○ 9 balance controller parameters (a set of *k_p_*, *k_v_* and *θ*_0_ parameters for each of the three muscles controlled by the balance controller)

The optimization was performed using the Covariance Matrix Adaptation Evolution Strategy (CMA-ES) algorithm, using the implementation available in the SCONE software [26].

Given the size of the parameter space, all optimizations in this work used as initial guess a set of parameters that allow the model to mimic the kinematics and kinetics of stable, unperturbed gait at 1 m/s. To obtain this set of parameters, we first optimized a well-known reflex controller for gait [11] (which is implemented in SCONE’s standard installation package) to walk at 1 m/s using a standard cost function aiming at maintaining the desired gait speed without falling, minimizing ground reaction forces, minimizing cost of transport, while penalizing non-physiological ranges of motion at the ankle and knee joints [11]. We then used the gait trajectory derived from optimizing the reflex controller as imitation target for an initial optimization of the hybrid controller. In this initial optimization, we ran 20 simulations using the hybrid controller optimizing a cost function consisting of two elements: J_gait_, which is a cost function element penalizing falls and deviations from the target speed (here also set at 1 m/s); J_imitation_, which is an element that minimizes the mean squared error between the states (positions and velocities) of all the model segments on the longitudinal plane (implemented using the native *mimic measure* function in SCONE). The weight for the J_gait_ element was set to be very high (w_gait_ = 100, against w_imitation_ = 1) so that the primary aim of the optimization would be to obtain a stable walking pattern. As the model optimizes to walk without falling for the whole duration of the simulation, the cost associated with J_gait_ goes to zero and the optimization effectively only minimizes the difference between the desired and actual biomechanics. The values of the parameters obtained from the best of the 20 initial optimizations were used as initial guess for all subsequent optimizations in this work.

### Stability and energy efficiency metrics

The aim of this work is to evaluate the interaction between stability and energy efficiency during gait and how they contribute to locomotor adaptations to external forces. Thus, we selected two cost function elements mapping to stability and energy efficiency. For the stability metric we developed a cost function element, J_stability_, that minimizes the jerk of the HAT complex in the anteroposterior direction, given its known correlation with gait stability [29]. We initially developed a cost function element based on the maximization of the margin of stability [20], which is a metric that we observed to reflect the stability component of locomotor adaptations in a previous work [16]. However, in preliminary simulations (not reported here), we found that maximizing the margin of stability in our setup led to unnatural gaits with exaggerated step length and thus the use of such a cost function would require the introduction of additional cost function elements controlling for step length, against our aim of comparing stability and efficiency. To track energy efficiency, we developed a cost function element, J_efficiency_, aiming at minimizing the cube of the muscular activations of the Hill-type muscles driving the model [10].

### Pareto front exploration

To evaluate the interaction between gait stability and energy efficiency during stable gait, we developed a set of optimizations aiming at defining the Pareto front represented by these two elements. We performed a series of optimizations initialized with the controller parameters obtained for the template gait, minimizing a cost function defined as the sum of three terms: J_gait_, J_stability_ and J_efficiency_. Also in this case, we selected w_gait_ = 100, but, as the metric is zero for all simulations where the model does not fall nor deviate from the target speed, and since the parameters’ initial guess reproduces a stable gait pattern at 1 m/s, effectively the simulations allow exploration of the Pareto front composed by the J_stability_ and J_efficiency_ elements. We normalized each objective using its *ideal* (best observable) and *nadir* (worst observable) values to ensure proper scaling. To determine the *ideal* and *nadir* values for both the J_stability_ and J_efficiency_ elements, we first ran two sets of 10 simulations with weight of 1 for one metric and 0 for the other one. The *ideal* value for each cost function element was picked as the lowest value observed across the simulations where the weight of the element was 1. Similarly, the *nadir* value was estimated as the highest observed value for a cost function element among the simulations where its weight was set to 0. It needs to be pointed out that this procedure does not return the true *ideal* and *nadir* values for the cost function elements, but rather their estimates for the selected optimization condition (stable gait starting from a pre-defined initial guess of the controller parameters). The *ideal* and *nadir* estimates for the J_stability_ and J_efficiency_ cost function elements were then used for the normalization of each metric following the formula:

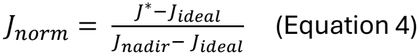

where J_norm_ is the normalized value of the metric, J* is the raw value of the metric after optimization and J_nadir_/J_ideal_ are the nadir and ideal estimates for the metric. We then performed 50 groups of 6 simulations, varying the weights applied to the normalized J_stability_ and J_efficiency_ cost function terms. Each group used a distinct pair of weights w_stability_ and w_efficiency_, obtained from linearly spaced combinations ranging from 0 to 1, subject to the constraint w_stability_ + w_efficiency_ = 1. For each combination of weights we performed 6 simulations and selected the result with the best fitness for analysis. We estimated the Pareto front of the cost function elements by analyzing the normalized values of J_efficiency_ and J_stability_ relative to each combination of weights and finding the points in the J_efficiency_ and J_stability_ space that were not dominated by other points. We estimated the optimal weight combination as the point on the Pareto front with the minimum Euclidean distance to the ideal point [0, 0] in the J_efficiency_ and J_stability_ space [30].

### The adaptation experiment

In this work, we aimed to replicate a robot-based locomotor adaptation experiment in which a commercial gait training device (Lokomat, Hocoma, Switzerland) was used to modify step length in healthy participants during treadmill walking. In the original experiments [14], [15], the robot applied velocity-dependent perturbations at the hip and knee joints during the swing phase of the right foot (Fig. 2), producing targeted changes in step length and step height while participants maintained a prescribed walking speed and cadence. The device constrains mediolateral motion, and outcomes were evaluated in the sagittal plane. Accordingly, two-dimensional simulations such as ours are appropriate, as lateral movements are mechanically restricted by the robot. In our simulations, we reproduced the experiment by applying forces directly at the foot, thereby mimicking the net mechanical effect of the joint-level perturbations. The magnitude and orientation of the desired perturbation force vector in a Cartesian coordinate system were computed using the following formula:

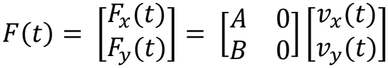

**Fig. 2.**
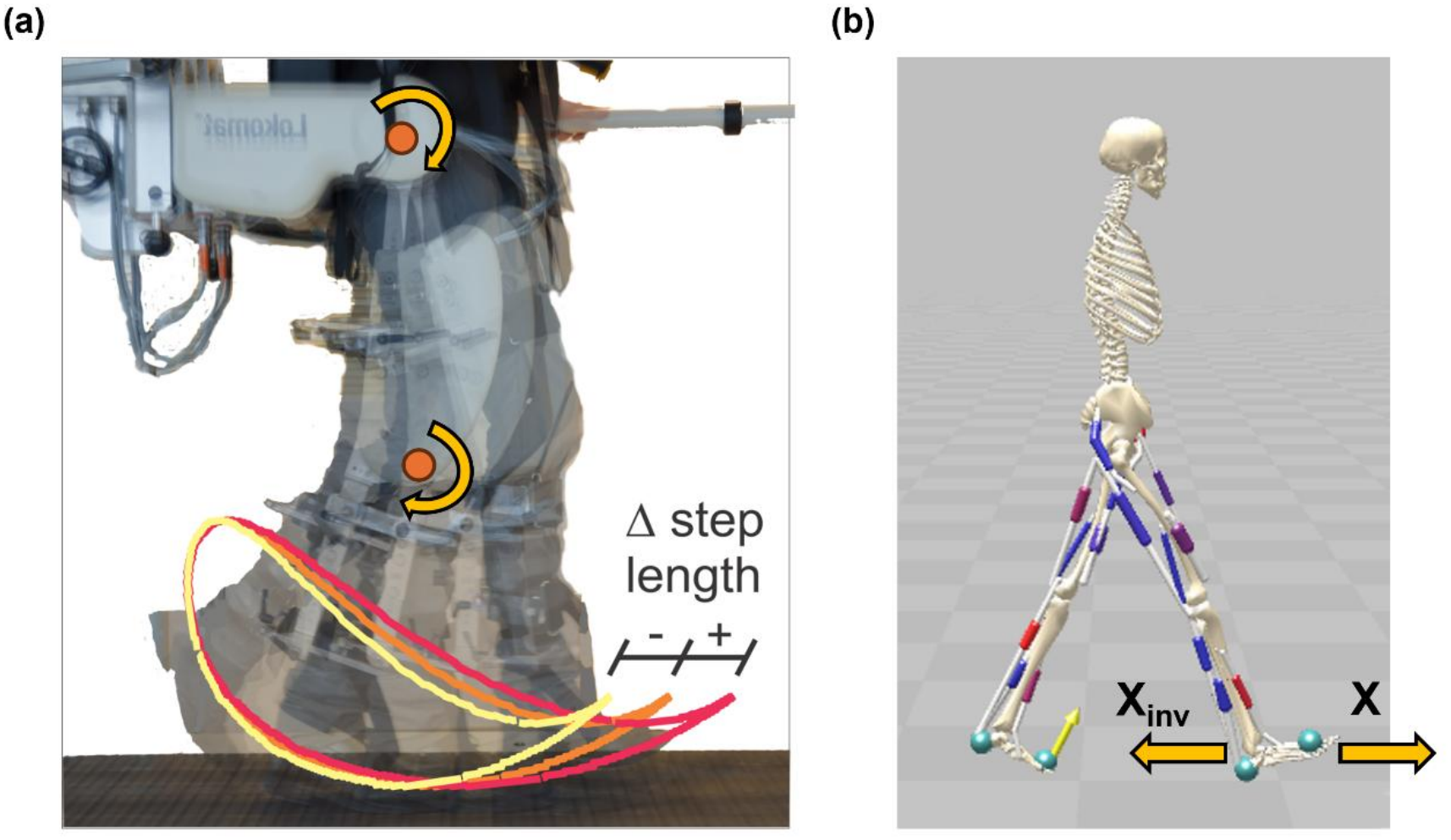
The locomotor adaptation experiment. (a) In the original experiments, the perturbations altering step length were applied by motors acting on the hip and knee joints (adapted from [14] and [15]). (b) In the simulations, the perturbations were directly applied on the center of mass of the calcaneus. In both experiments and simulations, the X perturbation was selected to increase step length while not altering step height, while the Xinv perturbation was selected to decrease step length while not altering step height.

Where F(t) is the perturbation force vector, F_x_(t) and F_y_(t) its components on the two axes, A and B are viscous damping coefficients and v_x_(t) and v_y_(t) are the x and y components of the velocity of the foot (or of the distal end of the robot in the case of the physical experiments). In both the experiments and the simulations the values of A and B were defined as A = A_gain_·cos(θ) and B = B_gain_·sin(θ), where θ is the angle of the perturbation in the Cartesian space and A_gain_ and B_gain_ are empirically derived values equal to 0.115·Sm and 0.690·Sm, with Sm being the subject mass, for the experiments and 0.15 and 0.3 for the simulations. In the original study, the Lokomat operated in backdriven, zero-force control mode; therefore, the only element not explicitly represented in our simulated replica of the experiment is the inertia of the robotic structure. In the experimental study, we performed a preliminary experiment [14] to determine the net effect on step length and step height of perturbations with different resultant angles at the foot. The aim of this preliminary experiment was to isolate perturbations with specific effects on step length and step height. Specifically, we used those results to select, among others, one perturbation that had a net positive effect on step length without affecting step height (X perturbation) and one perturbation that had a net negative effect on step length without affecting step height (X_inv_ perturbation).

We replicated this preliminary experiment in our simulations. We performed 36 sets of 10 optimizations with a cost function constituted only by the J_gait_ element, thus the only goal of the optimization was to obtain perturbed walking simulations where the model would not fall when walking while undergoing the perturbation for 10 seconds. In each of the 36 sets of 10 optimizations we used a single perturbation angle (from 0° to 350° at intervals of 10°) and we evaluated the net effect on step length and step height as the average (across the last 4 steps of each optimization and then across the 10 optimizations) change in step length and step height with respect to the unperturbed walking simulations. We calculated the values of step length and step height as the maximum longitudinal distance of the calcaneus from the pelvis and the maximum height of the calcaneus from the ground during each step respectively. Also in this case, we used this preliminary experiment to select one perturbation that had a positive effect on step length without affecting step height (X perturbation) and one perturbation that had a negative effect on step length without affecting step height (X_inv_ perturbation).

In the original experiments [14], [15] healthy participants experienced, among others, the X and X_inv_ perturbations for 60 steps and showed distinct patterns of step-length adaptation. Here we evaluated whether optimizing for stability and efficiency leads to the adaptation to the perturbations, intended as optimized behaviors where the net step-length effect of the perturbation is compensated for. Specifically, we investigated the effect that varying the weights w_stability_ and w_efficiency_ has on the rejection of the perturbation. In these optimizations, the temporal parameters of the CPGs (μ, σ and ω) were optimized for both legs (thus they were not kept identical between the legs) while all the other parameters (CPG gains, reflexes and Balance Controller) were kept the same between the two legs. Thus, these optimizations were run on a total of 113 parameters. This split optimization was performed to confirm, also in the simulations, the observation that adaptations are often obtained by modulating the timing of fixed sets of muscle synergies [15], [31]. In these analyses we ran sets of 10 simulations on 6 different combinations of weights w_stability_ and w_efficiency_ for the normalized J_stability_ and J_efficiency_ cost function elements (from [0; 1] to [1; 0] in steps of 0.2; hereafter, each combination is written as w_s/e_ = [w_stability_; w_efficiency_]). We evaluated the results by calculating the average step length in the 4 last steps of the best (in terms of fitness) of the 10 simulations for each combination of weights. We calculated, as in the original work [14], the % of compensation as the % reduction in the net step length change caused by the perturbation during the adapted phase.

### Biomechanics, EMG and Synergies comparisons

In our analysis we compared the joint angles, ground reaction forces (GRF) and muscular activations obtained in the simulations with experimental traces extracted from [32] and the timing of activation of muscles derived from [33]. The dataset in [32] comprises 138 healthy individuals during treadmill walking at self-selected speed. Of the participants, we selected the 58 participants who were younger than 50 years to decrease the presence of age-related characteristics in the gait patterns and muscular activations [34]. We quantified similarity in biomechanics and muscular activations using the root mean square error (RMSE) and Pearson’s correlation coefficient. Muscular activations were normalized to z-score before comparison. In a previous work [15] we characterized the adaptation process to the X and X_inv_ perturbations using muscle synergy analysis. Here we replicated the same analysis also for the simulated adaptation experiments. For consistency with the original work, we calculated 4 muscle synergies (using the non-negative matrix factorization algorithm [35]) from the muscular activation patterns extracted from the two stability/efficiency weight combinations yielding the highest adaptation percentage for each perturbation. We performed the analysis by either locking the synergies modules *M* to those extracted during unperturbed walking (as in [15]), thus allowing only the synergy weights *H* to vary, or by allowing variation in both *M* and *H*.

## Results

### Capacity of the controller to replicate unperturbed gait

Figure 3 shows the joint angles, GRFs and muscular activation z-scores obtained by optimizing the controller to imitate the biomechanics achieved by a reflex controller. Table SI1 presents the values of RMSE and Pearson’s coefficient of the comparison between the simulated and the average experimental traces. The controller accurately replicated the average experimental joint angles, with a slight over-flexion bias at the hip (Pearson = 0.97, RMSE = 8.26 degrees for the hip), an anticipated knee flexion in early stance and prolonged flexion during swing (Pearson = 0.91, RMSE = 11.27 degrees for the knee) and a slight over-flexion of the ankle during swing (Pearson = 0.87, RMSE = 5.22 degrees for the ankle). The GRF show the expected, but slightly anticipated, peaks at loading response and toe-off, with a less prominent valley in between (Pearson = 0.97, RMSE = 1.05 N/kg for the GRF). The simulated muscular activations were more dissimilar to the experimental ones when compared to the kinematics. This is not unexpected as the goal of the optimization was to track the kinematics and not the muscular activations. We observed values of RMSE between the z-scores equal to 1.03 ± 0.24 on average across muscles, indicating an average difference of about one standard deviation between simulated and experimental muscular activations. The highest observed RMSE was 1.38 for the RF muscle, which appears mostly out of phase with respect to its experimental counterpart (Pearson coefficient = −0.343), while the best RMSE was 0.77 for the BF, whose activation profile mostly falls inside the experimentally observed deviations. For the three muscles that were present in the model but not in the comparison dataset, we observed some discrepancies in the timing of activation, with the GMax presenting an anticipated activation in late swing, the SOL presenting a delayed activation in late stance and the ILP not presenting substantial activity during load acceptance.

**Fig. 3.**
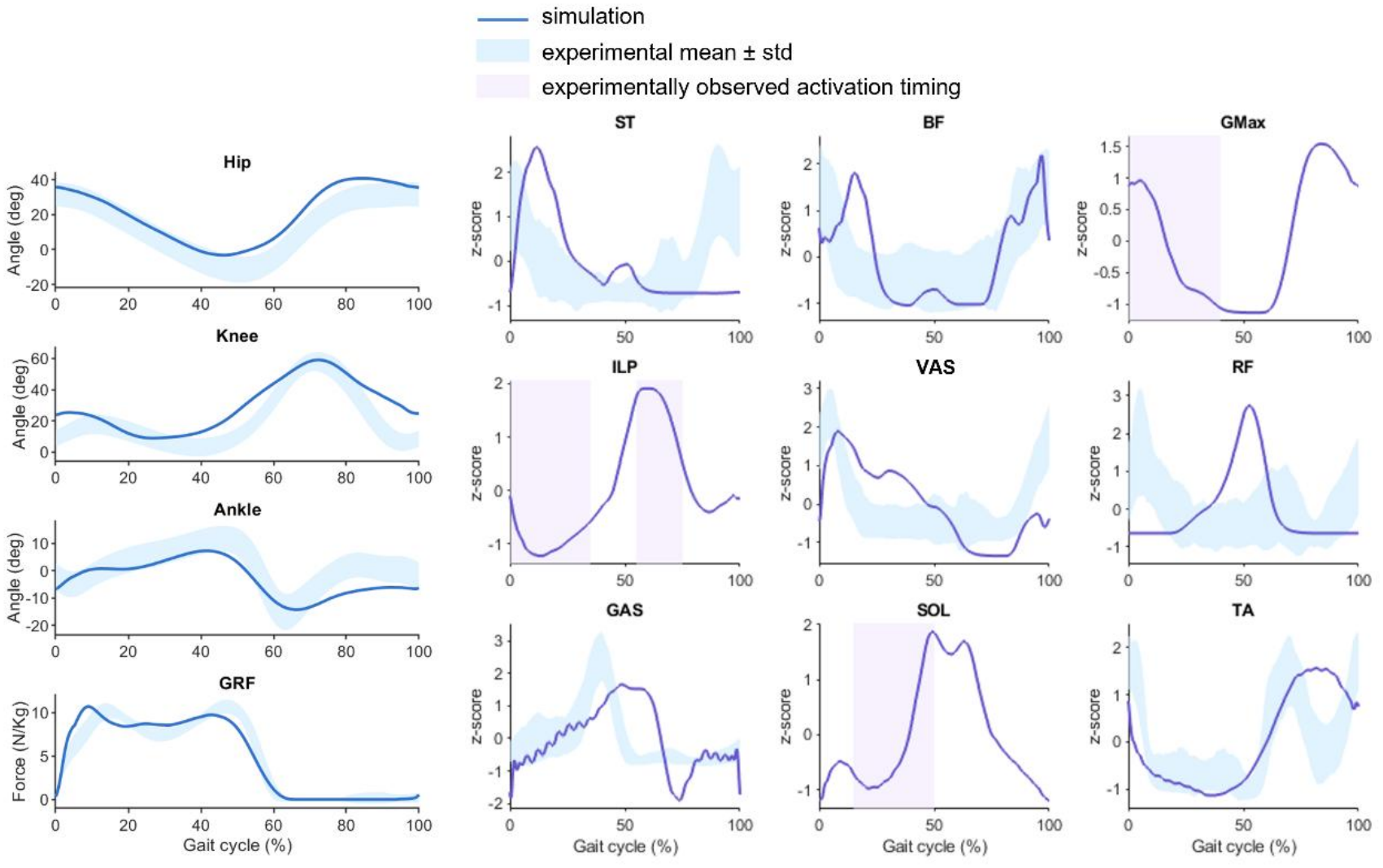
Kinematics and muscular activations associated with the template gait. The shaded light blue areas represent mean ± standard deviation of the kinematics and z-scored muscular activations derived from a publicly available dataset [32]. Activations of muscles that were present in the biomechanical model used in the simulation but not in the dataset were compared with normative activation timing estimated from [33].

### Stability and efficiency optimizations and pareto front estimation

Figure 4 shows the results on the cost function fitness for the simulations performed adjusting the weights of the normalized J_stability_ and J_efficiency_ cost function elements. The values of fitness obtained for the two cost function elements appear to form a convex Pareto front, with the optimal point (selected as the closest, in Euclidean distance, to the ideal point) corresponding to the weight pair w_stability_ = 0.76 and w_efficiency_ = 0.24. We observed a negative correlation between the stability fitness and the similarity of biomechanics and muscular activations to the experimental data (Fig. SI1a and SI1b), with lower (better) values of stability fitness correlating with higher RMSE in the kinematics (p < 0.01) and, as a non-significant trend, in the muscular activations (p = 0.078). The opposite was observed for the efficiency metric (Fig. SI1c and SI1d), with better efficiency correlating with higher similarity to experimental data, which was significant for both biomechanics (p < 0.01) and muscular activations (p = 0.012).

**Fig. 4.**
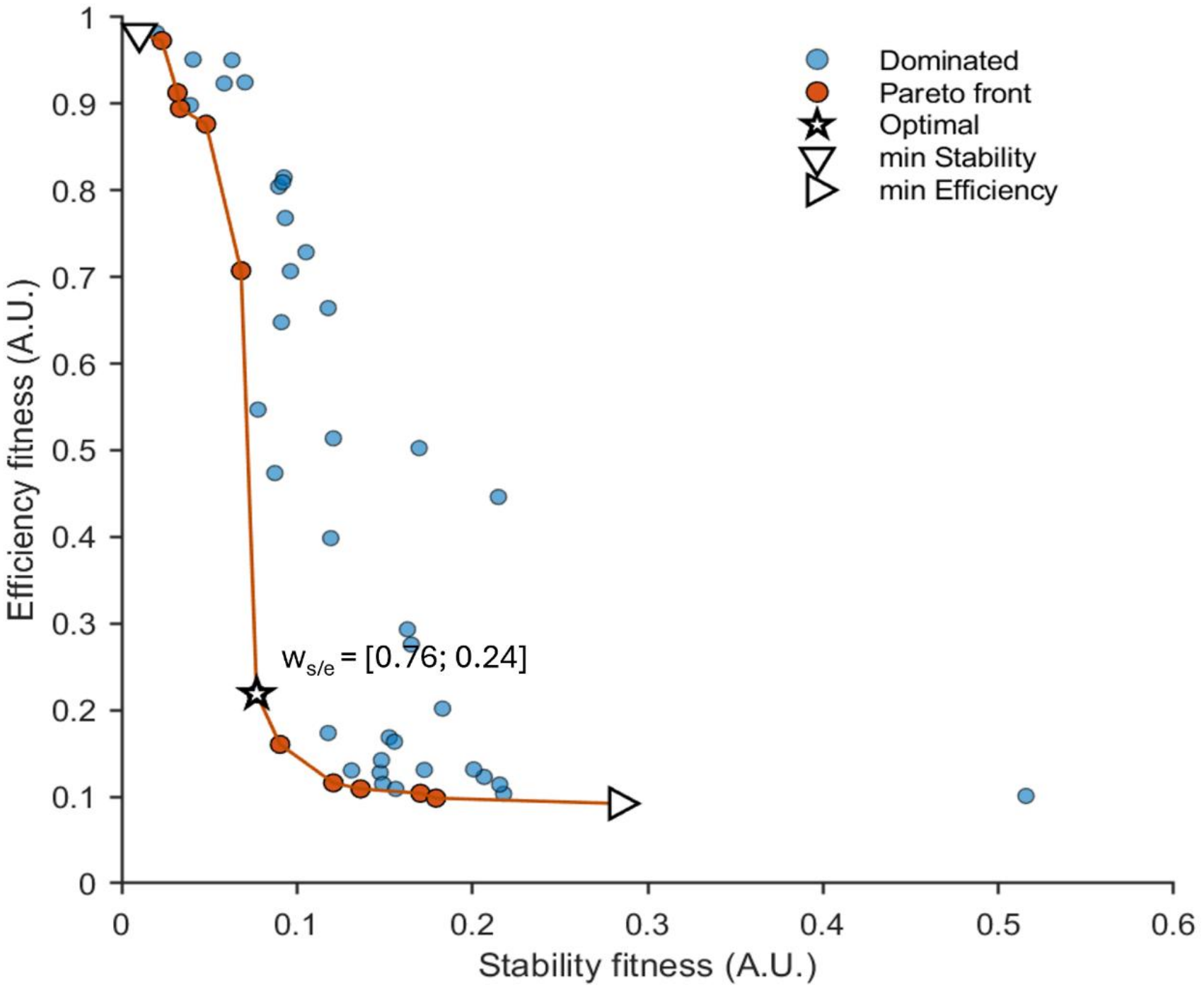
Optimizations for different combinations of stability and efficiency. Stability versus efficiency fitness for the normalized stability and efficiency cost function elements. The Pareto front consists of all non-dominated points (orange dots); dominated points (light blue dots) are scattered close to the front. The optimal point (star) was selected as the point on the Pareto front closest to the ideal point [0, 0]. Points of minimal stability and minimal efficiency fitness are also shown (triangles).

### Locomotor Adaptation simulations

We estimated the net effect on step length and step height of perturbations with different directions, as we did in the original experiments [14]. We found an effect of the perturbation angle on step length and step height that closely replicated that observed experimentally (Fig. 5). As expected, higher changes in step length were observed for perturbations acting mostly in the antero-posterior direction. Similarly, higher changes in step height were observed for perturbations acting mostly in the vertical direction. As in the original work, we used the directional experiment to select perturbations that had a net positive (X perturbation) or negative (X_inv_ perturbation) effect on step length, without affecting step height. We selected a 20° perturbation for the X perturbation (∼10% positive change in step length, 0% change in step height) and 200° for the X_inv_ perturbation (∼10% negative change in step length, <3% change in step height). For reference, in the original work the X and X_inv_ perturbations corresponded to 8° and 180° perturbation angles, both corresponding to ∼25% positive and negative change in step length.

**Fig. 5.**
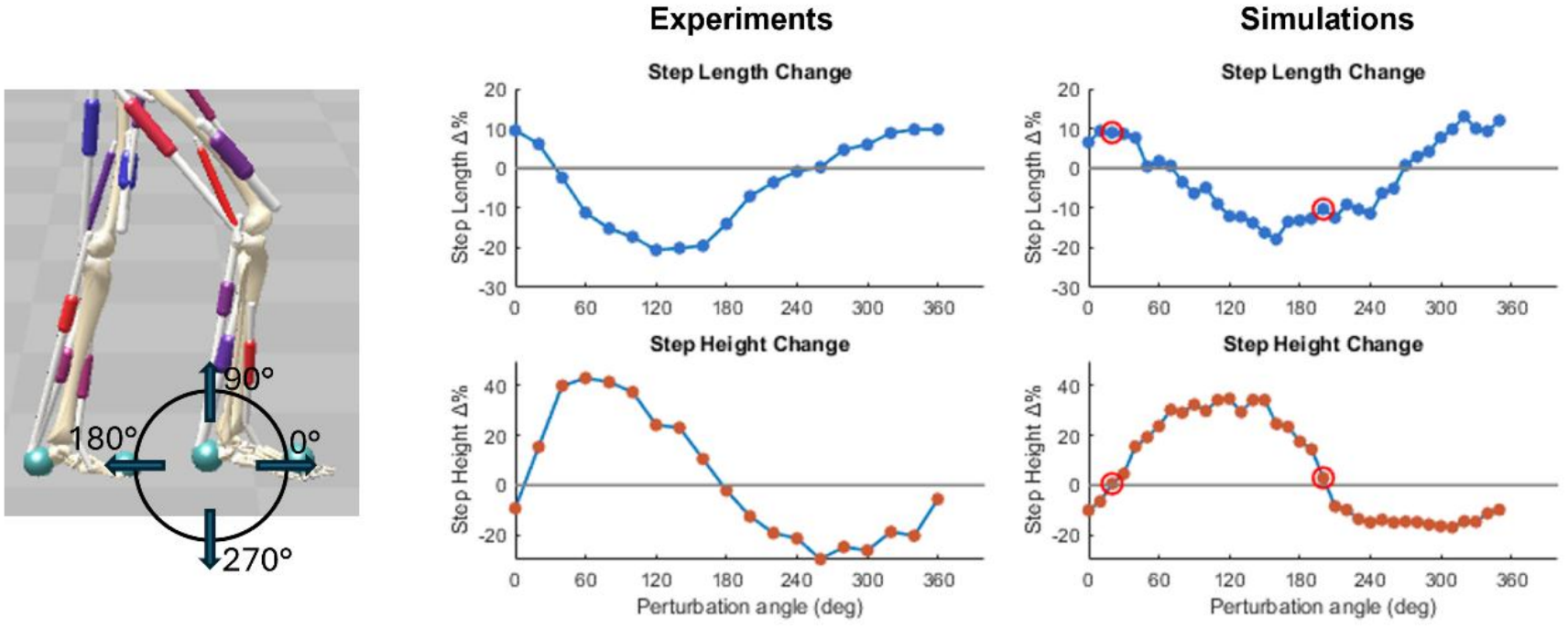
Perturbation direction experiment and simulation. Different perturbation directions were tested to evaluate their net effect on step length and step height. The reference frame for the angle of the perturbation (leftmost image) was set so that 0°/90°/180°/270° corresponded with a forward/upward/backward/downward perturbation. We compared step length and step height changes to different perturbation angles obtained in the experiments (from [14]) and in simulations, finding comparable trends. The red dots in the simulation results (rightmost plots) indicate the perturbation angles that were selected for further analysis, chosen as the perturbation angle inducing an increase in step length without affecting step height (X perturbation, 20° perturbation angle) and the perturbation angle inducing a decrease in step length without affecting step height (X_inv_ perturbation, 200° perturbation angle).

When analyzing how varying w_stability_ and w_efficiency_ influenced the compensation of the perturbation we found perturbation-specific behaviors (Fig. 6). For the X perturbation, optimizations that maximized stability over efficiency did not lead to adaptation, which was only observed for optimizations maximizing efficiency. Specifically, the weight combination w_s/e_ = [0.2; 0.8] led to 98% adaptation, while the combination w_s/e_ = [0; 1] led to 78%. We observed the opposite behavior for the X_inv_ perturbation, where optimizations maximizing stability (w_s/e_ = [1; 0] and w_s/e_ = [0.8; 0.2]) led to 58% and 70% adaptation, respectively. In a previous paper [15], we showed that adaptation behaviors in the X and X_inv_ experiments can be explained by the modulation of activation of fixed sets of 4 muscle synergies extracted during the unperturbed phase of the experiment. We then tested here whether the adaptation behaviors observed for X in the w_s/e_ = [0.2; 0.8] optimization and for X_inv_ in the w_s/e_ = [0.8; 0.2] optimization could be explained in the same way.

**Fig. 6.**
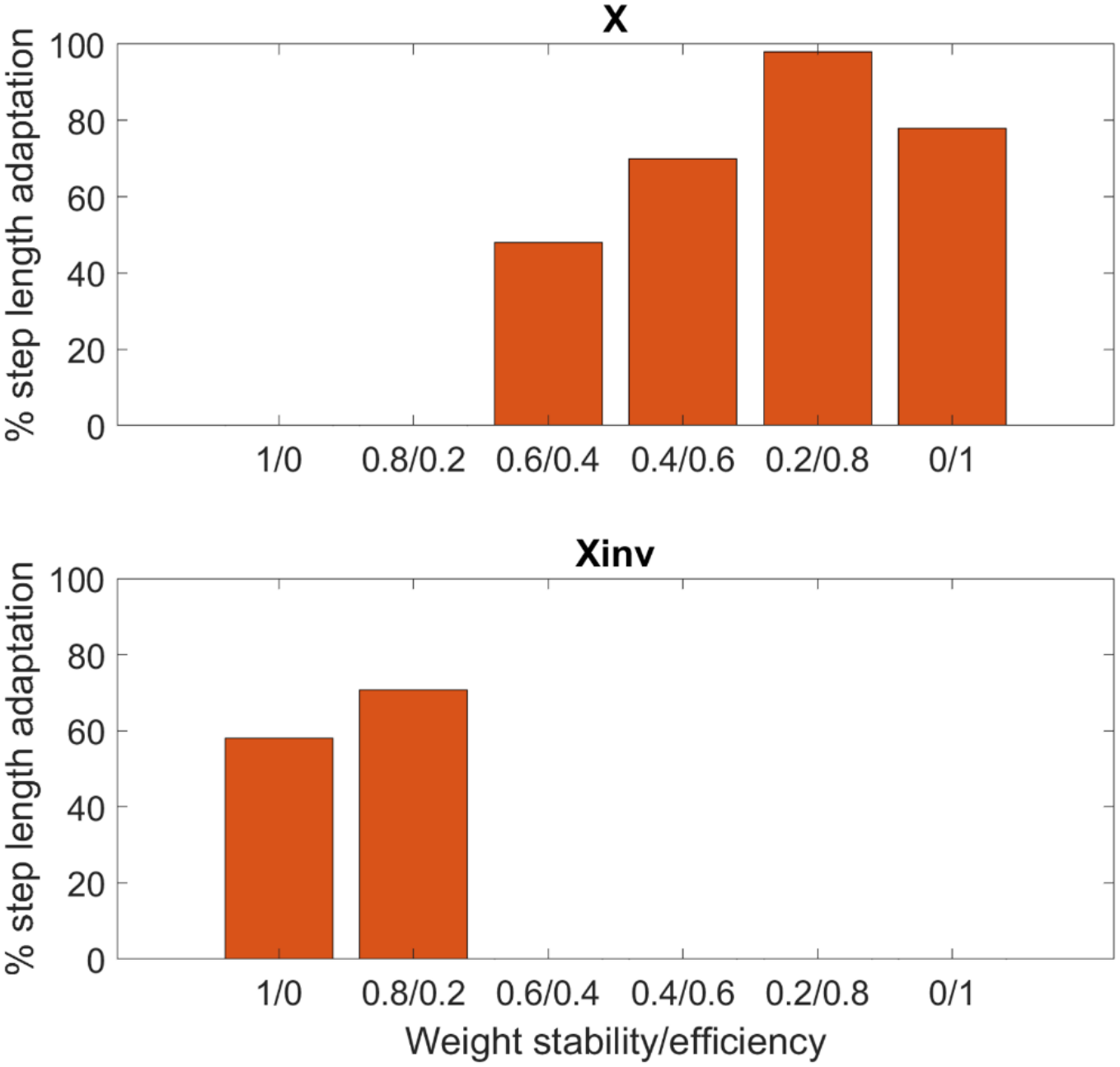
Perturbation rejection as a function of optimization goal. The perturbation rejection was calculated as the percentage of the change in step length induced by the perturbation that was compensated for (as in [14] and [15]). Optimizations were run with different combinations of stability and efficiency weights. Optimizing for efficiency led to rejection of the X perturbation (top plots) while optimizing for stability led to rejection of the X_inv_ perturbation (bottom plots).

When analyzing the composition of the synergies extracted during unperturbed gait (Fig. 7), we noticed a remarkable similarity between the activation patterns of the simulated and experimental synergies and substantial similarities in the synergy compositions. Synergy 1 includes the hip extensors and the ankle plantarflexor and is active during late swing; Synergy 2 includes knee extensors in both simulated and experimental data, but also knee flexors in simulations (indicating substantial co-contraction) and the ankle plantarflexor in the experimental data; Synergy 3 is remarkably similar between simulations and experiments and mostly consists of the recruitment of the ankle plantarflexors and the hip flexors during push-off; Synergy 4 consists of the activation of the hip flexors and ankle dorsiflexor (with some co-contraction with the SOL observed in the simulations) and is mostly active in early swing. When analyzing adaptation patterns, we noticed that, for the X perturbation, in the experimental data the adaptation is explained by an anticipation in the activation of Synergy 1 during swing, a decrease in activation of Synergy 2 during stance, an increase in activity of Synergy 3 during swing and an increase in activity of Synergy 4 during stance. In the simulations, we observed similar behaviors for Synergies 1, 2 and 4, but not for Synergy 3, which is delayed in late stance, suggesting similar adaptation mechanisms between the experiments and the simulations. For the X_inv_ perturbation, experimental data show that adaptation is mostly obtained through a delay in activation of Synergy 1 and Synergy 4, indicating a prominent role of the hip flexors and extensors in the adaptation. In the simulations we observed the opposite behavior for Synergy 1, where we again observed an anticipation of activation, and a delay in activation in Synergy 4 consistent with the experimental observation. All in all, considering also the difference in synergies composition, while adaptation patterns appear similar between experiments and simulations, in experiments adaptation is obtained through a temporal change in the engagement of the hip muscles, while in the simulations it appears to be more related to increased activity in the ankle plantarflexors.

**Fig. 7.**
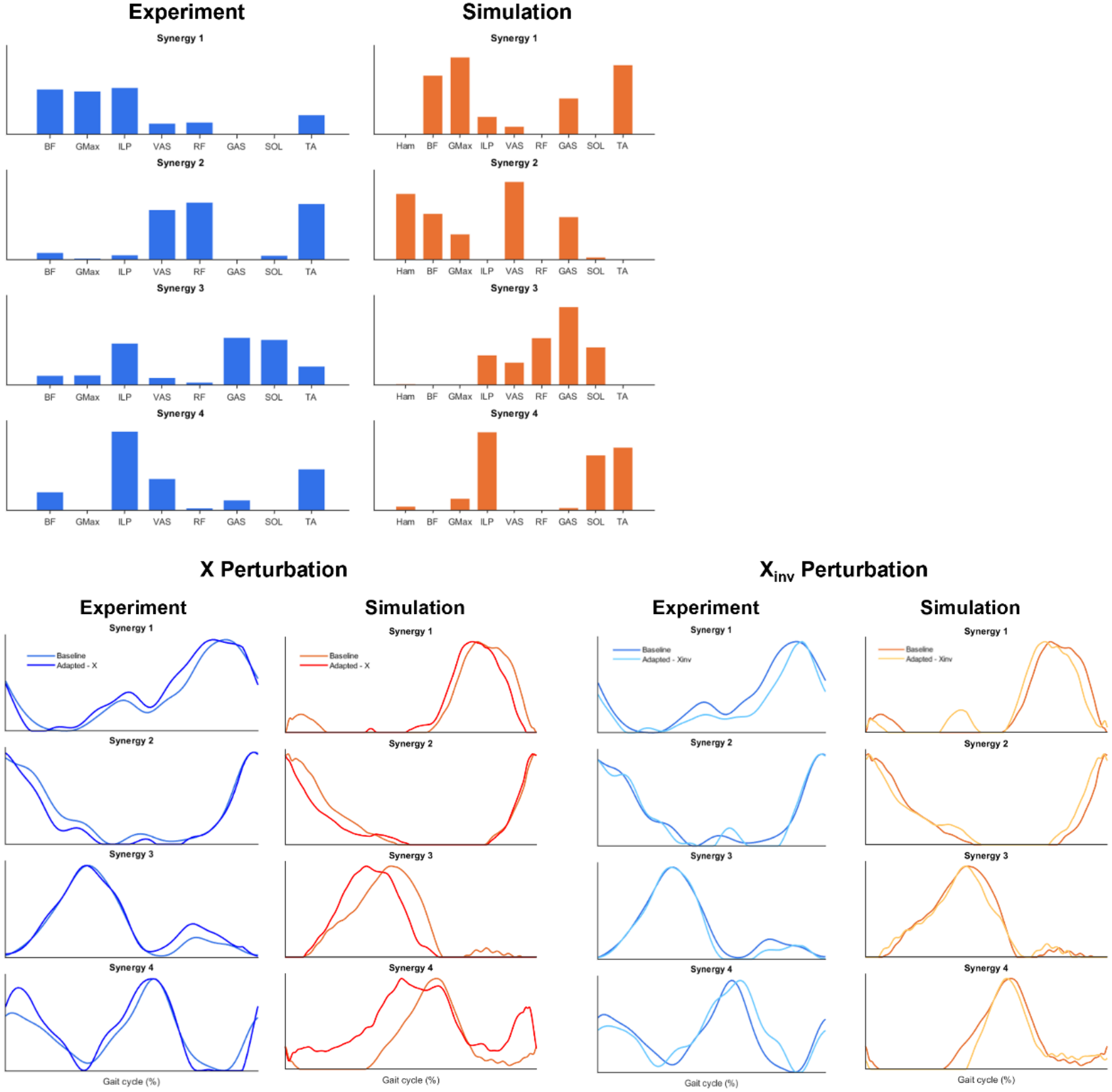
Comparison of muscle synergies for perturbation rejection between experiments and simulations. The top plots present the comparison between the fixed muscle synergy modules (extracted during unperturbed gait in the experiments [15] and from the data of the Template Gait in the simulations) for the experiments (blue) and the simulations (orange). Bottom plots represent the comparison between the experimental and simulated synergy activation patterns extracted during baseline and the late adaptation stage of the experiments [15] and for the template gait and the best stability/efficiency weights combinations for the simulations (w_s/e_ = [0.2; 0.8] for the X perturbation and w_s/e_ = [0.8; 0.2] for the X_inv_ perturbation).

## Discussion

This study examined the competing roles of stability and energy efficiency in perturbed and unperturbed gait using predictive simulations based on a physiologically inspired hybrid controller. We investigated first whether stability and energy efficiency are conflicting cost function elements during unperturbed gait optimizations, a hypothesis that was confirmed in our simulations. We then investigated whether optimization for stability and/or for energy efficiency explain the locomotor adaptation patterns previously observed in a robot-based paradigm [14], [15]. We found that optimizing for energy efficiency allowed the model to reject perturbations that increased step length, while optimizing for stability allowed to reject perturbations that had the opposite mechanical effect, consistent with the context-specific adaptation behaviors observed experimentally [15].

### Stability and efficiency are competing goals

We utilized an improved version of a physiologically inspired [28] hybrid CPG–reflex neural controller, which we previously demonstrated can drive a simple neuromechanical model to reproduce diverse lower-limb behaviors [5]. In our simulations, we used as the initial parameter guess for the controller a set of parameters that best replicate physiological healthy gait kinematics. Those parameters result in a “template gait”, which is characterized by muscular activations that, although not dissimilar from those observed using different control architectures on the same 2D neuromechanical model [4], [6], [11], present some differences with respect to normative ones (Fig. 3).

Using the parameters corresponding to the “template gait” as the initial guess, we performed a series of optimizations on cost functions defined as different weighted sums of stability and energy efficiency components. Stability and gait efficiency are primary elements shaping our gait behaviors [12], [22]. Human gait has been shown to have evolved for optimizing both energetic efficiency and stability, and to actively regulate these objectives during short-term motor adaptations [36]. As the “template gait” is the replication of a healthy gait pattern, it already represents a gait that is, indirectly, in some way optimized for stability and energy efficiency. Our optimizations thus represent variations of the “template gait” where stability and efficiency are primarily optimized with differing relative importance.

We found that the fitness levels for stability and energy efficiency obtained from our simulations resulted in a convex Pareto front (Fig. 4), indicating a clear trade-off between stability and efficiency, such that improvements in one objective were associated with progressive reductions in the other [37]. Thus, gait does not appear to reflect a single optimal solution but rather a continuum of admissible stability/efficiency compromises. Different locomotor behaviors may arise from context-dependent weighting of these objectives, and/or individuals may preferentially choose different points along the trade-off manifold according to task demands, environmental constraints, or subject-specific priorities. In this context, inverse optimal control approaches could be used to identify the subject- or context-specific operating point [38], [39], [40]. Interestingly, in our results, we found that optimizing the parameters of the “template gait” for any combination of stability and energy efficiency produced gait biomechanics that were generally more dissimilar to the normative gait than the original “template gait” and the “template gait” presented values of fitness for stability and efficiency that were far from the Pareto front (see Fig. SI2).

### Simulations suggest context-dependent adaptation goals

In this work we replicated a previous experimental paradigm where a robotic system was used to apply forces, at the hip and knee joints, that would induce targeted changes in step length and step height in healthy individuals during treadmill walking [14], [15]. The original experimental paradigm was implemented using the Lokomat system [41], which, in the configuration used in those experiments, constrained motion in the coronal plane. Our simulations were performed in a 2D scenario with no movement on the coronal plane. The Lokomat applies forces through motors acting on the hip and knee joints. In our simulations, unlike the experimental paradigm, perturbations were applied as external forces acting directly on the center of mass of the calcaneus.

In the experimental setup, the Lokomat was controlled to minimize interaction forces [42]. However, the inertia of the robotic system remained present. This aspect was not modeled in our simulations, nor was the physical interaction between the perturbing device and the participant. Despite these limitations in reproducing the original experimental conditions, the simulation of the effect of the perturbations in different directions was remarkably similar to its experimental equivalent (Fig. 5). After tuning the magnitude of the applied forces, perturbations in different directions produced changes in step length and step height that closely matched those measured experimentally, supporting the validity of the simulations despite the approximations. We selected two perturbations that produced net positive (X perturbation) and negative (X_inv_ perturbation) effects on step length without affecting step height and evaluated whether optimizing different combinations of energy efficiency and stability led to rejection of the perturbation. We found that optimizing for energy efficiency led to rejection of the perturbation increasing step length, while optimizing for stability led to rejection of the perturbation decreasing step length.

In our previous experimental works, we analyzed different aspects of the adaptation behaviors observed for both the X and X_inv_ experiments. Although we were able to observe a net increase in mechanical work when rejecting both the X and X_inv_ perturbations [14], our data could not clarify whether the adaptation behaviors we observed were due to policies maximizing stability and/or energy efficiency. When analyzing the changes in muscular activation associated with adaptation [15] we found that the X experiment was characterized by a progressive modification of activation dynamics, consistent with a gradual update of the original motor plan. When compared with the simulation results, this pattern suggests that the X adaptation reflects a progressive re-optimization of energy expenditure. In contrast, the X_inv_ perturbation produced an initial abrupt change in muscular activations, which was subsequently and progressively adjusted toward an adapted state that was closer to the original activation patterns than the initial response. This behavior is consistent with a rapid reflex-like response that was gradually down-modulated or recalibrated during the adaptation phase. The presence of a strong reflexive response suggests that the X_inv_ perturbation compromises gait stability and is consistent with the simulation results showing that X_inv_ is rejected only when the cost function prioritizes stability.

We found, in our simulations, that adaptation can be explained, in the synergies space, by fixed modules with variable activations, reinforcing the observation, supported by several experimental works in the lower [15], [16], [43] and upper limbs [31], [44], [45], that small perturbations can be compensated for by just altering the timing of fixed sets of motor modules. This result also suggests that the UBG model [28] represents well experimental results obtained in human locomotor adaptation paradigms.

The literature on locomotor adaptation is converging on a view of stability and energy efficiency as the main drivers of locomotor adaptations [16], [46]. Previous simulation studies have shown that adapting explicitly for energy efficiency, while keeping an implicit optimization of stability by avoiding falls or forcing periodicity, leads to simulations that can adapt to environmental changes [47], split-belt treadmill walking [48] or replicate the results of an efficiency-driven adaptation paradigm [49]. A work aiming at explaining split-belt adaptation using trajectory-optimization predictive simulations optimizing for energy efficiency, however, showed substantial residual asymmetry after adaptation, suggesting the presence, in humans, of additional optimized parameters, such as asymmetry or instability [50]. A recent simulation study demonstrated, on a simple, non-physiologically controlled walking model, that many locomotor adaptation experiment results can be explained as the response of a fast-reacting stabilizing controller that is then gradually optimized for performance [13]. Interpreting our results considering these findings suggests that the X perturbation poses a limited stability threat and therefore primarily requires performance optimization, whereas the X_inv_ perturbation requires an explicit focus on stability in order to be rejected.

### Physiological plausibility

Several works in the literature have replicated locomotor adaptations in predictive simulations of gait. These works were either based on controller-free trajectory optimization implementations [50], reflex-based control architectures [47], [48], or simple torque driven control [13]. In this work we replicate a known locomotor adaptation experiment on a physiologically inspired controller that combines rhythmic CPG control and reflexes. Reflex-based controllers can replicate different lower-limb behaviors with remarkable accuracy [51], [52]. However, reflex-only architectures are often considered an incomplete physiological account of human locomotor control because they omit rhythm-generating and descending control mechanisms [53]. Controllers including CPGs and reflex architectures, while still offering a simplified representation of the neural control of locomotion, explicitly model both the feedback driven and rhythmic feedforward aspects of locomotion control [4], [5], [54], [55], [56], [57]. From this perspective, modeling adaptation with a hybrid reflex–CPG controller offers potential insights on how the different components of control vary or co-vary during the adaptation process. In our work, as an example, we show that fixing CPG weights across legs while allowing only the temporal activations of the CPG to change unilaterally results in a physiologically accurate adaptation behavior, suggesting that adaptation is mostly due to temporal modulation of descending drives and task-specific modulation of the reflexes. It should be noted that in this work we did not model the progression of the adaptation process (e.g. by having an explicit model of the cerebellum [48]), but rather we treat the optimization results as “steady-state” behavior, or as the state of fully optimized gait in the presence of a perturbation based on the goal ascribed by the cost function. Thus, we can compare our optimizations with fully adapted behaviors observed at the end of the adaptation phase in our original experiments [14], [15], but we cannot make inferences about the evolution of the adaptation process.

## Supporting information

Supplementary materials including tables and figures

## Supplementary information

Table SI1, Fig. SI1 and Fig. SI2 are provided in the Supplementary Information file.

## Notes

### Competing Interest Statement

The authors have declared no competing interest.

### Funding

- Taighde Éireann - Research Ireland: 21/ FFP-P/10228

## References

[1] H. Geyer and H. Herr, “A Muscle-Reflex Model That Encodes Principles of Legged Mechanics Produces Human Walking Dynamics and Muscle Activities,” IEEE Trans. Neural Syst. Rehabil. Eng., vol. 18, no. 3, pp. 263–273, Jun. 2010, doi: 10.1109/TNSRE.2010.2047592.

[2] F. De Groote, A. L. Kinney, A. V. Rao, and B. J. Fregly, “Evaluation of Direct Collocation Optimal Control Problem Formulations for Solving the Muscle Redundancy Problem,” Ann. Biomed. Eng., vol. 44, no. 10, pp. 2922–2936, Oct. 2016, doi: 10.1007/s10439-016-1591-9.

[3] F. C. Anderson and M. G. Pandy, “Dynamic Optimization of Human Walking,” J. Biomech. Eng., vol. 123, no. 5, pp. 381–390, Oct. 2001, doi: 10.1115/1.1392310.

[4] A. Di Russo et al., “Investigating the roles of reflexes and central pattern generators in the control and modulation of human locomotion using a physiologically plausible neuromechanical model,” J. Neural Eng., vol. 20, no. 6, p. 066006, Dec. 2023, doi: 10.1088/1741-2552/acfdcc.

[5] G. Severini and D. Muñoz, “A physiologically inspired hybrid CPG/Reflex controller for cycling simulations that generalizes to walking,” PLOS Comput. Biol., vol. 21, no. 9, p. e1013494, Sep. 2025, doi: 10.1371/journal.pcbi.1013494.

[6] P. Schumacher et al., “Emergence of natural and robust bipedal walking by learning from biologically plausible objectives,” iScience, vol. 28, no. 4, p. 112203, Apr. 2025, doi: 10.1016/j.isci.2025.112203.

[7] L. De Vree and R. Carloni, “Deep Reinforcement Learning for Physics-Based Musculoskeletal Simulations of Healthy Subjects and Transfemoral Prostheses’ Users During Normal Walking,” IEEE Trans. Neural Syst. Rehabil. Eng., vol. 29, pp. 607–618, 2021, doi: 10.1109/TNSRE.2021.3063015.

[8] B. Su and E. M. Gutierrez-Farewik, “Simulating human walking: a model-based reinforcement learning approach with musculoskeletal modeling,” Front. Neurorobotics, vol. 17, p. 1244417, Oct. 2023, doi: 10.3389/fnbot.2023.1244417.

[9] A. Falisse, G. Serrancolí, C. L. Dembia, J. Gillis, I. Jonkers, and F. De Groote, “Rapid predictive simulations with complex musculoskeletal models suggest that diverse healthy and pathological human gaits can emerge from similar control strategies,” J. R. Soc. Interface, vol. 16, no. 157, p. 20190402, Aug. 2019, doi: 10.1098/rsif.2019.0402.

[10] M. Ackermann and A. J. Van Den Bogert, “Optimality principles for model-based prediction of human gait,” J. Biomech., vol. 43, no. 6, pp. 1055–1060, Apr. 2010, doi: 10.1016/j.jbiomech.2009.12.012.

[11] C. F. Ong, T. Geijtenbeek, J. L. Hicks, and S. L. Delp, “Predicting gait adaptations due to ankle plantarflexor muscle weakness and contracture using physics-based musculoskeletal simulations,” PLOS Comput. Biol., vol. 15, no. 10, p. e1006993, Oct. 2019, doi: 10.1371/journal.pcbi.1006993.

[12] J. C. Selinger, S. M. O’Connor, J. D. Wong, and J. M. Donelan, “Humans Can Continuously Optimize Energetic Cost during Walking,” Curr. Biol., vol. 25, no. 18, pp. 2452– 2456, Sep. 2015, doi: 10.1016/j.cub.2015.08.016.

[13] N. Seethapathi, B. C. Clark, and M. Srinivasan, “Exploration-based learning of a stabilizing controller predicts locomotor adaptation,” Nat. Commun., vol. 15, no. 1, p. 9498, Nov. 2024, doi: 10.1038/s41467-024-53416-w.

[14] I. Cajigas, A. Koenig, G. Severini, M. Smith, and P. Bonato, “Robot-induced perturbations of human walking reveal a selective generation of motor adaptation,” *Sci*. Robot., vol. 2, no. 6, p. eaam7749, May 2017, doi: 10.1126/scirobotics.aam7749.

[15] G. Severini, A. Koenig, C. Adans-Dester, I. Cajigas, V. C. K. Cheung, and P. Bonato, “Robot-Driven Locomotor Perturbations Reveal Synergy-Mediated, Context-Dependent Feedforward and Feedback Mechanisms of Adaptation,” Sci. Rep., vol. 10, no. 1, p. 5104, Mar. 2020, doi: 10.1038/s41598-020-61231-8.

[16] M. Zych, A. Cannariato, P. Bonato, and G. Severini, “Forward and backward walking share the same motor modules and locomotor adaptation strategies,” Heliyon, vol. 7, no. 8, p. e07864, Aug. 2021, doi: 10.1016/j.heliyon.2021.e07864.

[17] J. M. Finley, A. J. Bastian, and J. S. Gottschall, “Learning to be economical: the energy cost of walking tracks motor adaptation,” J. Physiol., vol. 591, no. 4, pp. 1081–1095, Feb. 2013, doi: 10.1113/jphysiol.2012.245506.

[18] H. J. Ralston, “Energy-speed relation and optimal speed during level walking,” Int. Z. Für Angew. Physiol. Einschl. Arbeitsphysiologie, vol. 17, no. 4, pp. 277–283, Oct. 1958, doi: 10.1007/BF00698754.

[19] M. Y. Zarrugh, F. N. Todd, and H. J. Ralston, “Optimization of energy expenditure during level walking,” Eur. J. Appl. Physiol., vol. 33, no. 4, pp. 293–306, 1974, doi: 10.1007/BF00430237.

[20] A. L. Hof, M. G. J. Gazendam, and W. E. Sinke, “The condition for dynamic stability,” J. Biomech., vol. 38, no. 1, pp. 1–8, Jan. 2005, doi: 10.1016/j.jbiomech.2004.03.025.

[21] H. E. Stokes, J. D. Thompson, and J. R. Franz, “The Neuromuscular Origins of Kinematic Variability during Perturbed Walking,” Sci. Rep., vol. 7, no. 1, p. 808, Apr. 2017, doi: 10.1038/s41598-017-00942-x.

[22] S. M. Bruijn and J. H. Van Dieën, “Control of human gait stability through foot placement,” J. R. Soc. Interface, vol. 15, no. 143, p. 20170816, Jun. 2018, doi: 10.1098/rsif.2017.0816.

[23] R. M. Alexander, “Optimization and gaits in the locomotion of vertebrates,” Physiol. Rev., vol. 69, no. 4, pp. 1199–1227, Oct. 1989, doi: 10.1152/physrev.1989.69.4.1199.

[24] J. M. Donelan, R. Kram, and A. D. Kuo, “Mechanical and metabolic determinants of the preferred step width in human walking,” Proc. R. Soc. Lond. B Biol. Sci., vol. 268, no. 1480, pp. 1985–1992, Oct. 2001, doi: 10.1098/rspb.2001.1761.

[25] S. L. Delp, J. P. Loan, M. G. Hoy, F. E. Zajac, E. L. Topp, and J. M. Rosen, “An interactive graphics-based model of the lower extremity to study orthopaedic surgical procedures,” IEEE Trans. Biomed. Eng., vol. 37, no. 8, pp. 757–767, Aug. 1990, doi: 10.1109/10.102791.

[26] T. Geijtenbeek, “SCONE: Open Source Software for Predictive Simulation of Biological Motion,” J. Open Source Softw., vol. 4, no. 38, p. 1421, Jun. 2019, doi: 10.21105/joss.01421.

[27] T. Geijtenbeek, “Hyfydy simulation software,” 2021. [Online]. Available: https://hyfydy.com

[28] S. Grillner and A. Kozlov, “The CPGs for Limbed Locomotion–Facts and Fiction,” Int. J. Mol. Sci., vol. 22, no. 11, p. 5882, May 2021, doi: 10.3390/ijms22115882.

[29] M. A. D. Brodie, H. B. Menz, and S. R. Lord, “Age-associated changes in head jerk while walking reveal altered dynamic stability in older people,” Exp. Brain Res., vol. 232, no. 1, pp. 51– 60, Jan. 2014, doi: 10.1007/s00221-013-3719-6.

[30] Z. Wang and G. P. Rangaiah, “Application and Analysis of Methods for Selecting an Optimal Solution from the Pareto-Optimal Front obtained by Multiobjective Optimization,” Ind. Eng. Chem. Res., vol. 56, no. 2, pp. 560–574, Jan. 2017, doi: 10.1021/acs.iecr.6b03453.

[31] G. Severini and M. Zych, “Characterization of the Adaptation to Visuomotor Rotations in the Muscle Synergies Space,” Front. Bioeng. Biotechnol., vol. 8, p. 605, Jun. 2020, doi: 10.3389/fbioe.2020.00605.

[32] T. Van Criekinge, W. Saeys, S. Truijen, L. Vereeck, L. H. Sloot, and A. Hallemans, “A full-body motion capture gait dataset of 138 able-bodied adults across the life span and 50 stroke survivors,” Sci. Data, vol. 10, no. 1, p. 852, Dec. 2023, doi: 10.1038/s41597-023-02767-y.

[33] J. Perry and J. Burnfield, Gait Analysis: Normal and Pathological Function, 2nd ed. Boca Raton: CRC Press, 2024. doi: 10.1201/9781003525592.

[34] T. Van Criekinge et al., “Age-related differences in muscle activity patterns during walking in healthy individuals,” J. Electromyogr. Kinesiol., vol. 41, pp. 124–131, Aug. 2018, doi: 10.1016/j.jelekin.2018.05.008.

[35] D. D. Lee and H. S. Seung, “Learning the parts of objects by non-negative matrix factorization,” Nature, vol. 401, no. 6755, pp. 788–791, Oct. 1999, doi: 10.1038/44565.

[36] G. Severini and M. Zych, “Locomotor adaptations: paradigms, principles and perspectives,” *Prog*. Biomed. Eng., vol. 4, no. 4, p. 042003, Oct. 2022, doi: 10.1088/2516-1091/ac91b6.

[37] K. Deb, Multi-Objective Optimization Using Evolutionary Algorithms. Chichester, UK: Wiley, 2004.

[38] K. Mombaur and D. Clever, “Inverse Optimal Control as a Tool to Understand Human Movement,” in Geometric and Numerical Foundations of Movements, J.-P. Laumond, N. Mansard, and J.-B. Lasserre, Eds., Springer Tracts in Advanced Robotics, vol. 117. Cham: Springer International Publishing, 2017, pp. 163–186. doi: 10.1007/978-3-319-51547-2_8.

[39] V. Q. Nguyen, R. T. Johnson, F. C. Sup, and B. R. Umberger, “Bilevel Optimization for Cost Function Determination in Dynamic Simulation of Human Gait,” IEEE Trans. Neural Syst. Rehabil. Eng., vol. 27, no. 7, pp. 1426–1435, Jul. 2019, doi: 10.1109/TNSRE.2019.2922942.

[40] J. Weng, E. Hashemi, and A. Arami, “Adaptive Reference Inverse Optimal Control for Natural Walking With Musculoskeletal Models,” IEEE Trans. Neural Syst. Rehabil. Eng., vol. 30, pp. 1567–1575, 2022, doi: 10.1109/TNSRE.2022.3180690.

[41] S. Jezernik, G. Colombo, T. Keller, H. Frueh, and M. Morari, “Robotic Orthosis Lokomat: A Rehabilitation and Research Tool,” Neuromodulation Technol. Neural Interface, vol. 6, no. 2, pp. 108–115, Apr. 2003, doi: 10.1046/j.1525-1403.2003.03017.x.

[42] H. Vallery, A. Duschau-Wicke, and R. Riener, “Generalized elasticities improve patient-cooperative control of rehabilitation robots,” in 2009 IEEE International Conference on Rehabilitation Robotics, Kyoto, Japan: IEEE, Jun. 2009, pp. 535–541. doi: 10.1109/ICORR.2009.5209595.

[43] C. P. McGowan, R. R. Neptune, D. J. Clark, and S. A. Kautz, “Modular control of human walking: Adaptations to altered mechanical demands,” J. Biomech., vol. 43, no. 3, pp. 412–419, Feb. 2010, doi: 10.1016/j.jbiomech.2009.10.009.

[44] C. De Marchis, J. Di Somma, M. Zych, S. Conforto, and G. Severini, “Consistent visuomotor adaptations and generalizations can be achieved through different rotations of robust motor modules,” Sci. Rep., vol. 8, no. 1, p. 12657, Aug. 2018, doi: 10.1038/s41598-018-31174-2.

[45] R. Gentner, T. Edmunds, D. K. Pai, and A. d’Avella, “Robustness of muscle synergies during visuomotor adaptation,” Front. Comput. Neurosci., vol. 7, p. 120, 2013, doi: 10.3389/fncom.2013.00120.

[46] S. A. Brinkerhoff et al., “The dual timescales of gait adaptation: initial stability adjustments followed by subsequent energetic cost adjustments,” J. Exp. Biol., vol. 227, no. 23, p. jeb249217, Dec. 2024, doi: 10.1242/jeb.249217.

[47] T. W. Dorn, J. M. Wang, J. L. Hicks, and S. L. Delp, “Predictive Simulation Generates Human Adaptations during Loaded and Inclined Walking,” PLOS ONE, vol. 10, no. 4, p. e0121407, Apr. 2015, doi: 10.1371/journal.pone.0121407.

[48] S. Fleischmann et al., “A model of the cerebellum generates gait adaptations in a reflex-based neuromusculoskeletal model during split-belt walking,” J. NeuroEngineering Rehabil., vol. 22, no. 1, p. 256, Nov. 2025, doi: 10.1186/s12984-025-01818-2.

[49] A. D. Koelewijn and J. C. Selinger, “Predictive Simulations to Replicate Human Gait Adaptations and Energetics With Exoskeletons,” IEEE Trans. Neural Syst. Rehabil. Eng., vol. 30, pp. 1931–1940, 2022, doi: 10.1109/TNSRE.2022.3189038.

[50] M. Price, M. E. Huber, and W. Hoogkamer, “Minimum effort simulations of split-belt treadmill walking exploit asymmetry to reduce metabolic energy expenditure,” J. Neurophysiol., vol. 129, no. 4, pp. 900–913, Apr. 2023, doi: 10.1152/jn.00343.2022.

[51] E. K. Bunz, D. F. B. Haeufle, S. Schmitt, and T. Geijtenbeek, “A spinal network of proprioceptive reflexes can produce a variety of bipedal gaits,” *Commun*. Biol., vol. 9, no. 1, p. 36, Dec. 2025, doi: 10.1038/s42003-025-09307-x.

[52] D. Muñoz, C. De Marchis, L. Gizzi, and G. Severini, “Predictive simulation of sit-to-stand based on reflexive-controllers,” PLOS ONE, vol. 17, no. 12, p. e0279300, Dec. 2022, doi: 10.1371/journal.pone.0279300.

[53] O. Kiehn, “Decoding the organization of spinal circuits that control locomotion,” Nat. Rev. Neurosci., vol. 17, no. 4, pp. 224–238, Apr. 2016, doi: 10.1038/nrn.2016.9.

[54] D. Muñoz, D. Holland, and G. Severini, “Internal model-based modular control reproduces multiple lower-limb behaviours and their transitions within a single simulation,” bioRxiv, Dec. 2023, doi: 10.1101/2023.12.04.569887.

[55] G. Taga, “A model of the neuro-musculo-skeletal system for human locomotion: I. Emergence of basic gait,” Biol. Cybern., vol. 73, no. 2, pp. 97–111, Jul. 1995, doi: 10.1007/BF00204048.

[56] J. Duysens and A. Forner-Cordero, “A controller perspective on biological gait control: Reflexes and central pattern generators,” Annu. Rev. Control, vol. 48, pp. 392–400, 2019, doi: 10.1016/j.arcontrol.2019.04.004.

[57] F. Dzeladini, J. Van Den Kieboom, and A. Ijspeert, “The contribution of a central pattern generator in a reflex-based neuromuscular model,” Front. Hum. Neurosci., vol. 8, p. 371, Jun. 2014, doi: 10.3389/fnhum.2014.00371.

