## Supplementary materials including tables and figures for "The competing role of stability and efficiency during gait and locomotor adaptations: a simulation study"

This document reports the supplementary analyses on the similarity between the simulated gait patterns and experimental reference data, and on the position of the “template gait” with respect to the estimated stability/efficiency Pareto front.

### 1. Similarity between simulated and experimental gait

Table SI1 reports the Pearson’s correlation coefficients and the RMSE between the simulated and the average experimental joint angles, ground reaction forces (GRF) and muscular activations reported in [32], for four representative simulations: the “template gait”, obtained from the imitation-based initial optimization; the gait corresponding to the optimal point of the Pareto front ($w_{stability} = 0.76$, $w_{efficiency} = 0.24$); and the gaits corresponding to the best stability and best efficiency fitness values. RMSE values are expressed in degrees for the joint angles, in N/kg for the GRF and in z-score units for the muscular activations.

| | **Template gait** | | **Optimal point** | | **Best stability** | | **Best efficiency** | |
| --- | --- | --- | --- | --- | --- | --- | --- | --- |
| | **Pearson** | **RMSE** | **Pearson** | **RMSE** | **Pearson** | **RMSE** | **Pearson** | **RMSE** |
| **Hip** | 0.974 | 8.26 | 0.973 | 17.297 | 0.977 | 18.018 | 0.967 | 13.425 |
| **Knee** | 0.912 | 11.27 | 0.925 | 15.646 | 0.812 | 19.980 | 0.916 | 9.499 |
| **Ankle** | 0.871 | 5.22 | 0.727 | 5.546 | 0.742 | 5.020 | 0.497 | 6.761 |
| **GRF** | 0.970 | 1.05 | 0.981 | 0.837 | 0.944 | 1.411 | 0.974 | 0.977 |
| **ST** | 0.072 | 1.214 | 0.080 | 1.224 | 0.105 | 1.208 | -0.023 | 1.289 |
| **BF** | 0.648 | 0.776 | 0.745 | 0.668 | 0.313 | 1.061 | 0.415 | 0.983 |
| **VL** | 0.434 | 1.006 | 0.379 | 1.053 | 0.392 | 1.042 | 0.690 | 0.749 |
| **RF** | -0.343 | 1.380 | -0.294 | 1.362 | -0.381 | 1.404 | -0.396 | 1.412 |
| **GAS** | 0.435 | 1.012 | 0.398 | 1.042 | 0.350 | 1.082 | 0.585 | 0.866 |
| **TA** | 0.642 | 0.799 | 0.577 | 0.864 | 0.552 | 0.889 | 0.579 | 0.862 |

**Table SI1.** Similarity between simulated and experimental gait (experimental data from [32]). Kinematic and GRF traces are compared directly; muscular activations are compared after z-score normalization.

### 2. Similarity to experimental data along the stability/efficiency trade-off

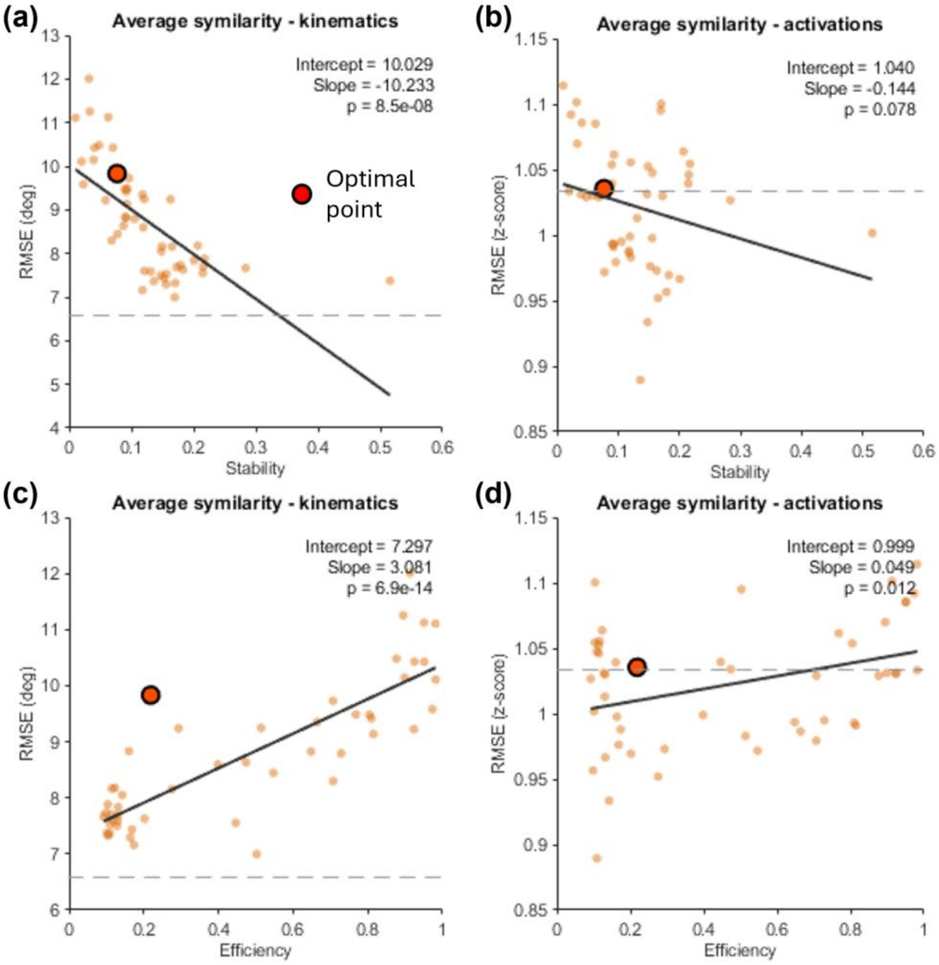


**Figure SI1.** Relationship between the normalized fitness of the $J_{stability}$ (a, b) and $J_{efficiency}$ (c, d) cost function elements and the average similarity to the experimental kinematics (a, c) and muscular activations (b, d). Each dot represents the best simulation obtained for one combination of $w_{stability}$ and $w_{efficiency}$; the red circle marks the optimal point of the Pareto front. The dashed grey line indicates the value obtained for the “template gait”. Black lines are the linear regressions, with intercept, slope and p-value reported in each panel.

The gait patterns obtained by optimizing the different combinations of stability and efficiency all showed lower similarity to the experimental kinematics than the template gait (dashed grey line, Fig. SI1a and SI1c). Similarity to the experimental kinematics was systematically related to both objectives, but in opposite directions: better (lower) stability fitness was associated with larger kinematic RMSE ($p < 0.01$, Fig. SI1a), whereas better efficiency fitness was associated with smaller kinematic RMSE ($p < 0.01$, Fig. SI1c). The same trends were present, but considerably weaker, for the muscular activations ($p = 0.078$ for stability, Fig. SI1b; $p = 0.012$ for efficiency, Fig. SI1d), whose RMSE remained close to the template gait value across the whole range of weight combinations.

### 3. Gait patterns of the representative solutions and position of the template gait

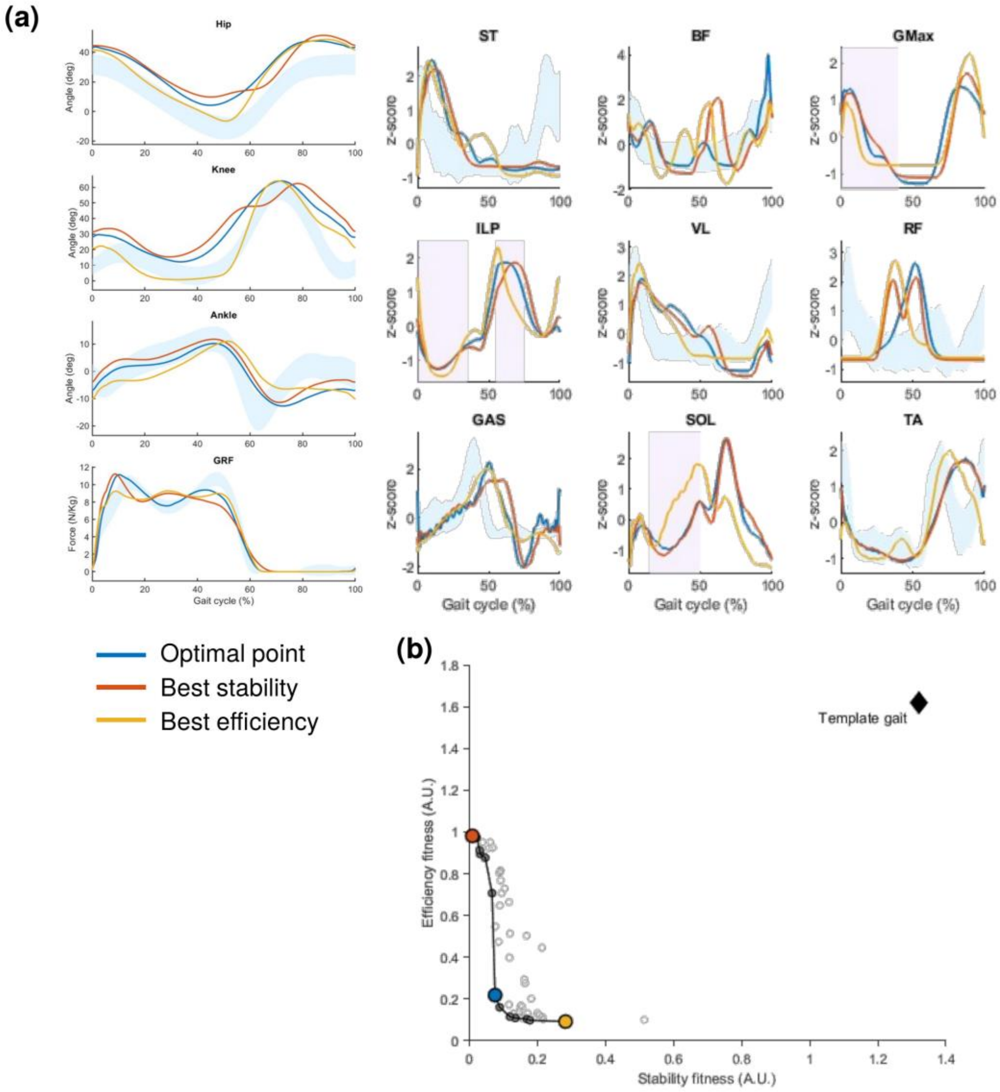



**Figure SI2.** (a) Joint angles, GRF and muscular activations (z-scores) obtained for the simulations corresponding to the optimal point of the Pareto front (blue), to the best stability fitness (red) and to the best efficiency fitness (yellow). Light blue bands represent the experimental data from [32]; pink shaded areas indicate the expected timing of activation [33] for the muscles not included in the experimental dataset. (b) normalized stability and efficiency fitness values of all the simulations (grey circles), estimated Pareto front (black line) and position of the “template gait” (black diamond).

The gait pattern associated with the optimal stability/efficiency point was characterized by increased overall hip flexion, decreased knee range of motion with increased flexion during stance, and ankle and GRF patterns similar to the experimental ones (Fig. SI2a). Its muscular activations were not dissimilar from those obtained in the template gait and were mostly consistent with the experimental ones, with the exception of the RF muscle.

Maximizing stability resulted in a gait pattern similar to that obtained for the optimal weight combination, with decreased hip and knee flexion but realistic ankle behavior. The GRF presented an anticipated second peak during the stance phase, and the muscular activations were generally similar to those observed for the optimal weight combination. Maximizing efficiency improved hip and knee similarity to the experimental data, but decreased ankle plantarflexion and introduced a peak in the GRF where the mid-stance valley is usually observed. Also in this case the muscular activations were similar to those of the optimal weight combination, with the exception of the RF and SOL muscles, which both presented anticipated peaks, corresponding to a more realistic activation for the SOL.

We also evaluated the values of the stability and efficiency cost function elements yielded by the template gait, i.e. by the gait pattern best replicating the experimental kinematics. The template gait yielded normalized stability and efficiency values of 1.32 and 1.62 respectively (Fig. SI2b), indicating that the gait pattern most similar to the experimental data lies far from the optimality values obtained when explicitly optimizing for stability and/or efficiency.

### 4. Optimality and sub-optimality of the simulated gait patterns

The distance of the template gait from the Pareto front is expected, since neither stability nor efficiency were the variables directly optimized when obtaining that gait, although the template gait can be considered, as mentioned in the main text, a gait “indirectly” optimized for both. However, this distance is not, on its own, informative: we do not have an estimate of the size of the feasible space, and we therefore cannot establish whether the most biomechanically accurate solution is relatively close to the Pareto front when compared with all feasible solutions.

Despite their limitations – which include the simplicity of the biomechanical model and of the control architecture, the fact that the optimizations were performed around a pre-optimized minimum, the comparison against average normative data, and the inability to quantify the size of the Pareto feasible space – these results are consistent with the view that gait, and more broadly human movement, although shaped by optimality principles, operates under systematic sub-optimality [S1], [S2]. Such sub-optimality may arise from multiple sources, including motor and sensory noise [S3] and task-irrelevant variability [S4]. Predictive gait simulations based on the minimization of a scalarized cost function can only identify solutions on or near the Pareto front. Consequently, such formulations cannot represent sub-optimal behaviors within the feasible solution space and are therefore unlikely to closely reproduce subject-specific motor patterns.

### References cited in this Supplementary Information ([32] and [33] refer to the main-text reference list)


[32] T. Van Criekinge, W. Saeys, S. Truijen, L. Vereeck, L. H. Sloot, and A. Hallemans, “A full-body motion capture gait dataset of 138 able-bodied adults across the life span and 50 stroke survivors,” Sci. Data, vol. 10, no. 1, p. 852, Dec. 2023, doi: 10.1038/s41597-023-02767-y.

[33] J. Perry and J. Burnfield, Gait Analysis: Normal and Pathological Function, 2nd ed. Boca Raton: CRC Press, 2024, doi: 10.1201/9781003525592.

[S1] A. Bersani, G. Davico, and M. Viceconti, “Modeling Human Suboptimal Control: A Review,” J. Appl. Biomech., vol. 39, no. 5, pp. 294–303, Oct. 2023, doi: 10.1123/jab.2023-0015.

[S2] F. J. Valero-Cuevas, M. Venkadesan, and E. Todorov, “Structured Variability of Muscle Activations Supports the Minimal Intervention Principle of Motor Control,” J. Neurophysiol., vol. 102, no. 1, pp. 59–68, Jul. 2009, doi: 10.1152/jn.90324.2008.

[S3] A. A. Faisal, L. P. J. Selen, and D. M. Wolpert, “Noise in the nervous system,” Nat. Rev. Neurosci., vol. 9, no. 4, pp. 292–303, Apr. 2008, doi: 10.1038/nrn2258.

[S4] J. P. Scholz and G. Schöner, “The uncontrolled manifold concept: identifying control variables for a functional task,” Exp. Brain Res., vol. 126, no. 3, pp. 289–306, May 1999, doi: 10.1007/s002210050738.
